# Individual and Alzheimer’s disease-related differences in Biondi body amyloid 3-D morphologies in human choroid plexus epithelial cells

**DOI:** 10.64898/2026.12.02.770912

**Authors:** Michael J. Neel, Todd J. Soo, Irene Nguyen, Natarsha Vukalovich, William Huang, Sam Ghahremani, Kimia Keshvardoost, Shuhao Chen, Zohaer Muttalib, Seongjoon Won, Sara Khan, Michael Phelan, Brett A. Johnson, Edwin S. Monuki

**Author notes:** Correspondence: Edwin S. Monuki.

## Abstract

Biondi bodies are a unique class of intracellular amyloid found in choroid plexus epithelial cells of aged humans. Previous studies have focused on their relative abundance as assessed in thin postmortem sections, which has not allowed a full appreciation of their three-dimensional morphologies. In the present study, we developed a whole-mount staining protocol that enabled 3-D visualization and categorization of these morphologies. We find that, in contrast to other amyloid aggregates, Biondi bodies possess distinct and circumscribed shapes and that individual humans differ from one another in the relative distributions of these morphologies. Overall Biondi body prevalence was correlated with the relative proportions of certain morphologies, suggesting pathways of maturation. Furthermore, relative distributions were associated with Alzheimer’s disease (p = 0.055), in which more complex shapes were relatively more abundant.

## INTRODUCTION

The choroid plexus (ChP) performs a variety of homeostatic functions within the brain, including, but not limited to, secretion of cerebrospinal fluid (CSF) and formation of the blood-CSF barrier [1–4]. With aging, the ChP undergoes a number of degenerative changes that are likely to impair these important functions [5–8]. One such age-related change [8–18], which is detailed further in our accompanying paper [19], is the formation of Biondi bodies (BBs) within the ChP epithelial cells (CPECs). With important exceptions [19?], BBs are typically not present until middle age, when they abruptly begin to appear and continue to accumulate with advancing age [10, 18, 19], showing a clustered spatial distribution suggestive of a prion-like spread [19].

BBs contain an amyloid component that can be stained with silver stains [9], thioflavin S [10–12], periodic acid Schiff’s stain [8], and Congo-red [13], as well as an auto-fluorescent, lipofuscin-like core that can be stained with lipid stains such as Sudan Black [9]. Immunolabeling and cryo-EM of BB filaments have identified the amyloidogenic lysosomal transmembrane protein TMEM106B as a component of a majority of BBs in aged human choroid plexus, focusing primarily on individuals with neurodegenerative diseases [20,21]. BBs have typically been studied in thin sections of postmortem material, where in contrast to the tangled or plaque-like structures typifying most amyloid aggregates, they appear as strikingly discrete structures that are commonly described as “rings”. Other shapes are apparent [9, 12], although many of these may have arisen as sectioning plane artifacts, confounding interpretation.

For this paper, we developed a whole-mount staining and imaging workflow that allows an appreciation of the actual 3D structures of BBs, revealing an impressive variety of unique morphologies that lended themselves to categorization and quantitative analysis. Using this workflow, we characterized BB morphologies across 37 individuals. We found that these morphologies can differ significantly across individuals, that some structures may represent maturation of others, and that particular structures tend to be positively or negatively associated with Alzheimer’s disease (AD).

## METHODS

### Human tissue

Human autopsy samples were obtained from two sources: the University of California Irvine Medical Center (UCIMC) autopsy service and UCI’s Alzheimer’s disease Research Center (ADRC) tissue repositories (Supplemental file 1). Cases were assigned a randomly generated code, and the same code was used for our accompanying paper on BB prevalence and load [19]. Tissue from both UCI sources were collected from the atrium of the lateral ventricle at autopsy from brains fixed in either 10% formalin (UCIMC) or 4% paraformaldehyde (ADRC). These tissues were then stored in phosphate buffered saline (PBS) with 0.05% sodium azide.

### Thioflavin S-staining of BBs

ChP autopsy samples were first micro-dissected to obtain sand grain-sized pieces of tissue. For each case, approximately 6-12 pieces of tissue were taken, making sure to obtain pieces from multiple locations on the autopsy sample. This tissue was then transferred to netwell inserts with 74 micron mesh size (#3477, Corning) in 12-well tissue culture plates for free-floating staining with Thioflavin S (ThS). Tissue pieces were first washed in PBS for 5 minutes followed by two 5-minute washes in 50% ethanol. Tissue was then stained in 0.5% (w/v) thioflavin-S (#T1892-25G, Millipore-Sigma) in 50% ethanol for 10 minutes followed by two 10 minute washes in 50% ethanol and three 10-minute washes in PBS. After washings, the tissue was stained with 2 µg/ml Hoechst (#H1399, ThermoFisher) in PBS for 10 minutes and then washed in PBS two times for 5 minutes each. For tissue mounting onto slides, 2 layers of SecureSeal imaging spacers (#70327-20S, Electron Microscopy Sciences) were first adhered to Superfrost Plus glass slides (#22037246, Fisherbrand) to reduce tissue compression due to cover slipping. The mounting area was then wetted with phosphate-buffered saline with a small amount of Triton X-100 to reduce surface tension, and tissue was transferred using a small paintbrush. Mounted slides were then dried for a few minutes until most excess solution was gone but not fully dried. Slides were then covered slipped with Fluoromount G (#0100-01, SouthernBiotech).

To visualize BBs in association with lipid droplets, 12-micron cryosections of fixed choroid plexus were mounted on SuperFrost Plus slides (Fisher). They were then incubated for 15 minutes in 60% isopropanol containing 5 mg/ml ThS and 5 mg/ml Oil red O, briefly rinsed in 60% isopropanol and water, followed by light hematoxylin counterstaining and mounting with Fluoromount G. Images were acquired using a Keyence BZ-X810 microscope.

### Imaging

ThS stained whole-tissue slides were imaged on an Olympus FV3000 laser-scanning confocal spectral inverted microscope using a Plan-Apo 40X /1.25 oil objective. 1024 pixel by 1024 pixel z-stack images were acquired at 0.3107 µm/pixel resolution (318 µm x 318 µm) and a step size of 0.41 µm. The number of steps acquired varied from sample to sample and could be as high as 200-300 steps based on tissue flatness and depth-associated attenuation of fluorescence signal. Fields having sufficient depth to generate about 200 z-stack slices were chosen either to contain numbers of BBs characteristic of the case or to maximize the number of BBs if few were present overall.

### BB morphology annotation and categorization

Annotation was carried out using Imaris viewer software for 3D visualization of BB morphologies. First, to help track counting progress, maximum-intensity projections were generated from image z-stacks using ImageJ (NIH) and a 7×7 grid overlay was applied to each projection. BBs were then quantified in a random order based on the grid square overlay, starting with non-adjacent grid squares and completing analysis of entire grids, until all or at least 300 inclusions were counted. (Most cases had more than 300 inclusions in the imaged field, and in a single case with more than 700 inclusions, different random samples of 300 inclusions each gave similar relative distributions.) Supplement file 1 details the number of BBs analyzed for each case. Cases with fewer than 100 BBs in the 3D image were eliminated from further analysis. Each inclusion included in the analysis was assigned one of nine exclusive categories (crescents, rings, kettlebells, tear drops, single-halos, double-halos, rods, green-only crescents, and multiple inclusions (MI)) as well as any number of non-exclusive categories (green ringed (GR), multiple additional prong (MP), multiple autofluorescence (MAF) (Table 1).

**Table 1.** Categories for classification of Biondi body 3-D morphologies.

| Category | Description |
|---|---|
| Crescent | Two ThS-positive prongs extending from an autofluorescent red lipofuscin-like core |
| Green-only crescent | Two ThS-positive prongs similar to crescents, but without a red lipofuscin-like core |
| Ring | A complete ThS-positive annulus with a red lipofuscin-like component similar to a jewel on a ring |
| Kettlebell | Similar to a ring, but with a ThS-positive loop that forms a handle-like shape attached to one side of the red lipofuscin-like component |
| Tear drop | A red lipofuscin-like component with a single ThS prong |
| Single-halo | A red, globular lipofuscin-like core surrounded by a flat ThS-positive ring in one plane and exhibiting no prongs |
| Double-halo | Same as single-halo, but with at least two ThS-positive rings around a red lipofuscin-like core |
| Rod | Relatively linear ThS-positive aggregate that does not taper and is without a red lipofuscin-like component |
| Multiple inclusions | A clustered set of four or more small inclusions of the same kind clearly contained within a single cell |
| Green- ringed (GR) | BBs with prongs, but which also possessed a flat green ring surrounding a red lipofuscin-like core |
| Multiple additional prongs (MP) | BBs with at least one additional distinct prong beyond that which defines their major category: for tear drops, the multiple prongs extend from the same side of the red lipofuscin-like component |
| Multiple auto-fluorescence (MAF) | BBs with more than one distinct red lipofuscin-like component |

### Principal component analysis (PCA) of BB morphologies

Due to the statistical interdependence inherent in compositional data, measured compositional percentages of BB morphological categories were first transformed into additive log-ratios with crescents as the reference category using the scikit-bio python library v0.5.6 [22]. The crescent category was chosen as a reference because all cases had abundant examples of this morphology (Supplemental file 1). Once transformed, PCA was performed using the Scikit-learn python library v0.23.2 [23].

## Statistics

Statistical analysis was done under guidance of the UCI Center for Statistical Consulting. Pearson correlations were performed in python using the built in SciPy package. Analysis of covariance (ANCOVA) and multiple analysis of covariance (MANCOVA) was conducted with SPSS version 28 software using additive log-ratio transformed data (similar to our PCA analysis).

## RESULTS

### Biondi bodies have a variety of distinct morphologies

Prior studies on BBs have focused on 2D images of thin tissue sections, but these images do not fully capture the complex 3D morphologies of BBs. To address this, we analyzed BBs in 3D using confocal microscopy. We developed an imaging/staining protocol that took dissected ChP tissue stained with Thioflavin-S (ThS) and mounted them onto glass slides with spacers to reduce tissue compression and morphology distortion. These slides were then imaged by confocal microscopy and visualized using Imaris viewer software (Fig. 1a, Fig. S1, movie in Supplemental file 2).

**Fig. 1.**
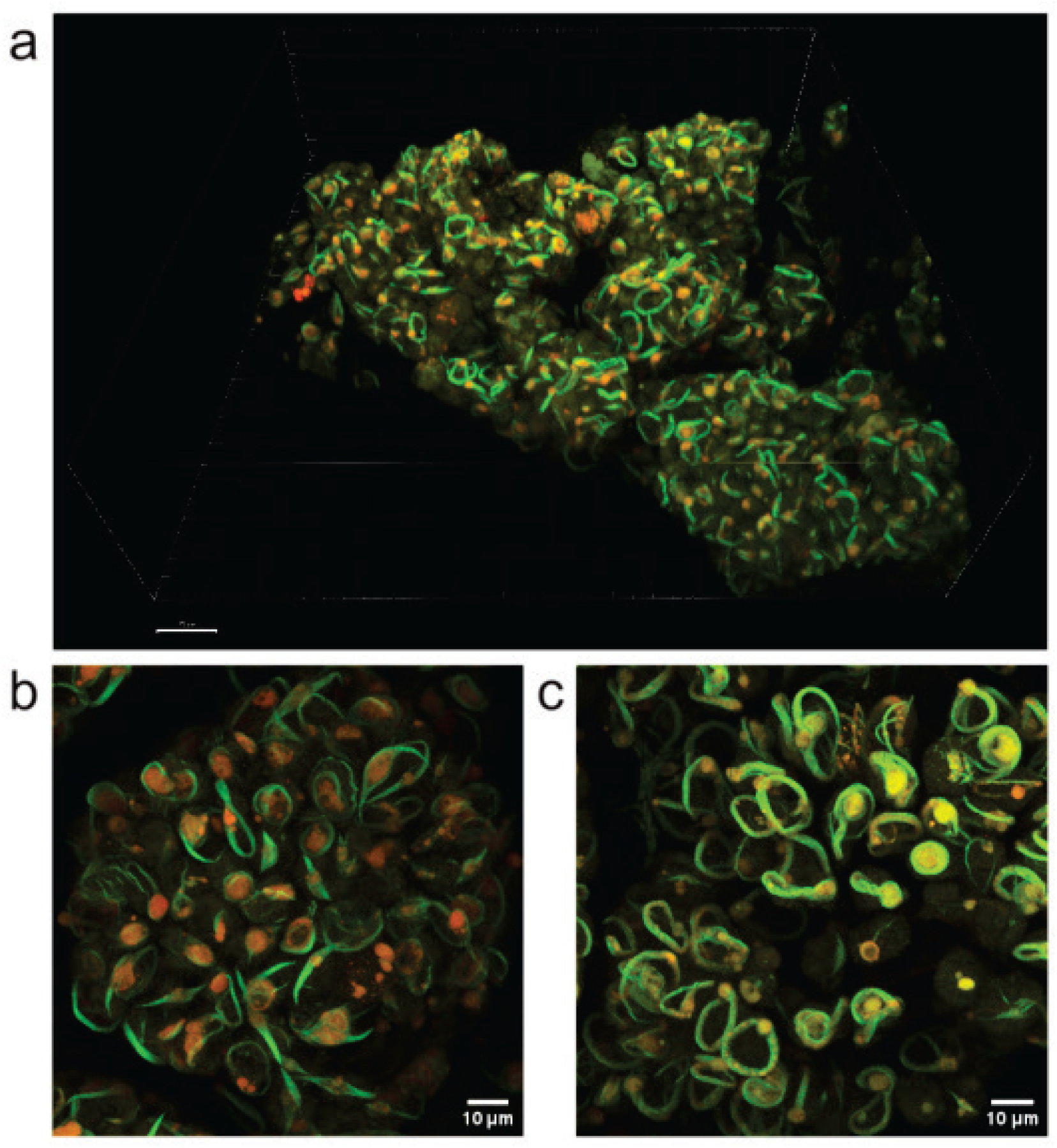
3D and 2D images of ThS-stained human ChP highlight the large variety of BB morphologies. (**A**) Example 3D confocal z-stack image visualized using Imaris viewer software. Scale bar is 30 **μ**m. (**B**) Z-projection images from cases 551543 (**left**) and 094880 (**right**) exhibiting the variety of BBs morphologies that can be observed within a case and the impression that cases might differ in their relative distribution of morphologies.

We found that BBs can present with a wide variety of well-defined, circumscribed morphologies that seemed qualitatively to differ in character and relative proportions from individual to individual (Fig. 1b vs 1c). To capture and quantify the variety of BBs, we developed a categorization system to classify the majority of their morphologies, which we visualized by zooming into and rotating manually the confocal images using Imaris software. 2D projections that exemplify these categories are illustrated in Fig. 2, but a true appreciation of the uniqueness of the morphologies can be better gained by viewing rotating 3D images (Supplemental file 3).

**Fig. 2.**
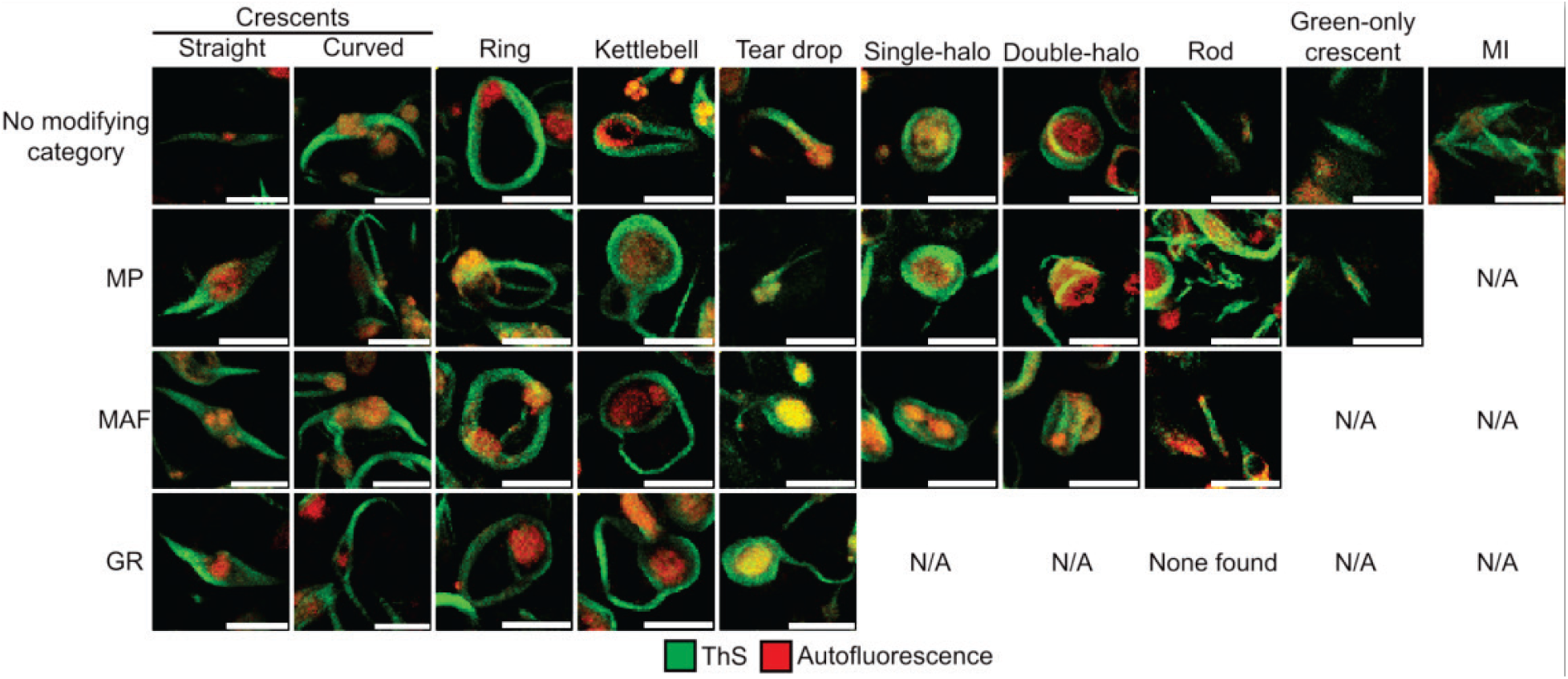
Examples of the categories of BB morphologies that were quantified in this study. Columns represent major exclusive categories. Rows represent variations of these major categories with non-exclusive modifying categories. Scale bars are 10 **μ**m.

The range of morphologies included annular as well as mono-, bi-, and multi-pronged structures. The number of BBs within a single CPEC also varied, ranging from one or a few BBs to a large number of clustered, small BBs which we have labeled “multiple inclusions” (MI). The majority of BBs contained a single autofluorescent core that appeared either red or yellow in our three-channel images, but some BBs contained additional autofluorescent (AF) components, and others lacked autofluorescence altogether. In addition to the aforementioned differences that lended themselves to categorization, BBs also differed in other ways that were not part of the further analyses we report here (Fig. S2). For example, the multiple inclusions category included both very small ThS-positive segments evoking the impression of small fragments (Fig. S2a) or clustered, small, fully-formed BBs (Fig. S2b), and in one case (#503195), the multiple inclusions decorated spheroids of autofluorescence (Fig. S2c). The thickness of the BB prongs also differed across samples (Fig. 1b vs 1c), and whereas many ThS-stained rings primarily occupied two dimensions and were tapered in thickness away from the autofluorescent core, some had abrupt bends (Fig. S2d in), and some were uniformly thick throughout.

The categorization system we selected consisted of both exclusive and non-exclusive categories (Table 1). Exclusive categories included crescents, rings, kettlebells, tear drops, single-halos, double-halos, green-only crescents, rods, and MIs (Fig. 2, Supplemental file 3). Non-exclusive categories (Fig. 2) included BBs with multiple distinct auto-fluorescent components (MAF), more prongs than the basic category exemplars (MP), and ThS positivity encasing the AF component, producing a green-rim (GR). Most BBs that we encountered could be described with this categorization system. BBs with unique morphologies that did not fit into the categorization system were also observed, but they were relatively rare and tended to be confined to individual cases (Fig. S2e).

BBs in the crescent category were typically fairly symmetrical on either side of the AF core, but occasionally displayed asymmetry. Analysis of relative symmetry did not yield evidence of different modes. Crescents were initially annotated into straight (spindle-shaped) and curved versions, the straighter of which were far more abundant and generally smaller. However, post-hoc analysis of the curvature of these two categories did not show a clear distinction, and the two categories were therefore combined (Fig. S3). On rare occasions (2.6% of the time), the prongs of a large crescent bypassed each other, wrapping back around towards the AF core (Fig. S2f).

### Biondi body morphologies differ across individuals

We quantified BBs by measuring the relative numbers of the distinct morphological categories in each of multiple individuals. Due to the amount of time and resources required for the annotation of many large 3D images, “stereology inspired” sampling strategies were used to measure morphologies (see Methods). Because we had multiple annotators quantifying morphologies, we first looked at the inter-observer variation of our workflow. Data collected from multiple annotators on the same images showed an average Pearson correlation coefficient of 0.86 between annotators with individual correlation coefficients ranging between 0.98 and 0.48 (Fig. 3).

**Fig. 3.**
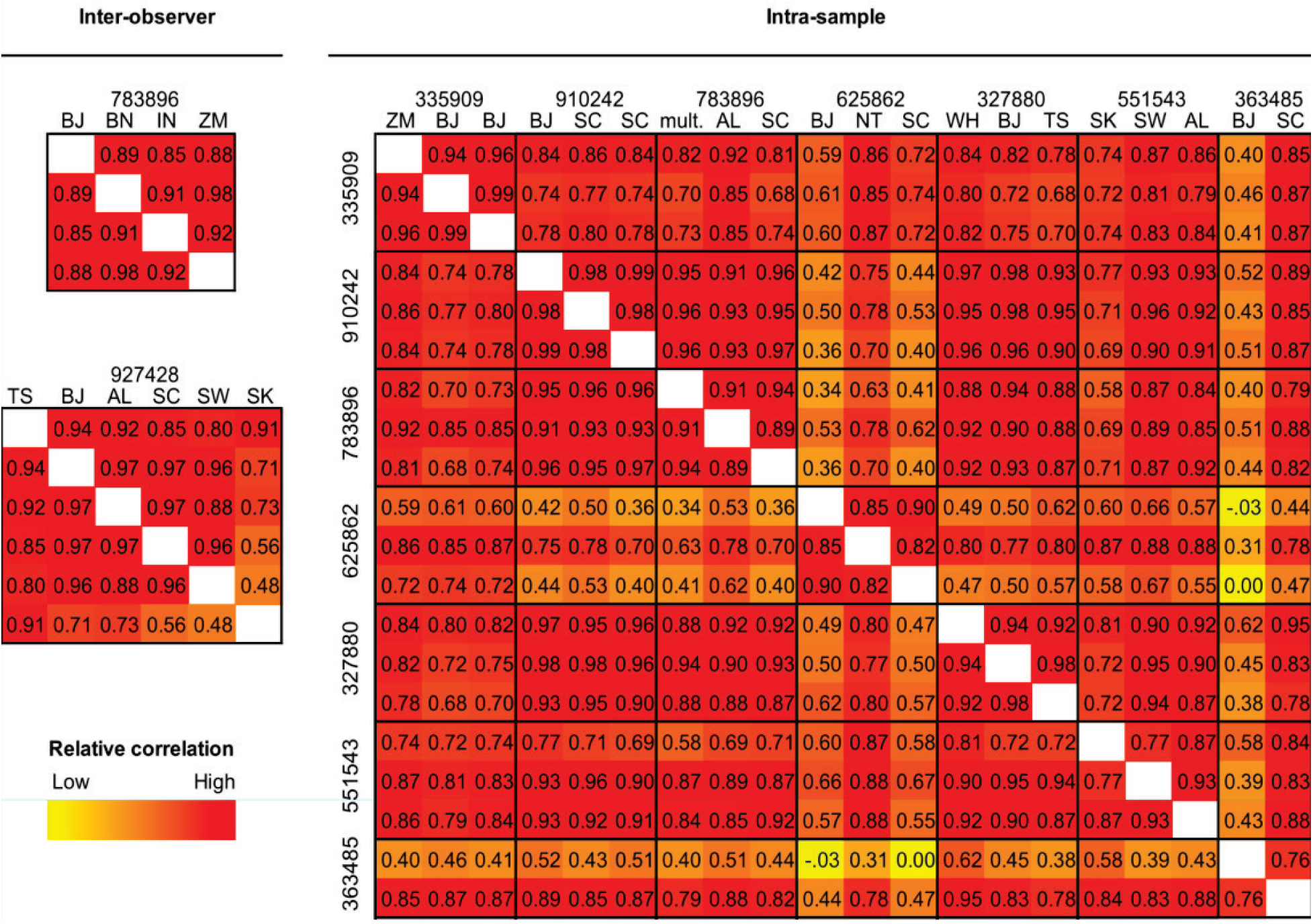
Inter-observer and intra-sample analysis of BB morphologies shows high correlations both among annotators and among ChP samples from the same case, but generally lower correlations between different cases. (**A**) Correlation tables showing pairwise Pearson correlation coefficients of morphologies between annotators on the same image. Each row/column represents a unique human annotator. (**B**) Correlation table showing pairwise correlation coefficients of morphologies between different images from the same case and between different cases. Each row/column represents a unique image that was quantified. Different specimens from the same case are grouped within bordered boxes.

To determine whether distributions of morphological categories were characteristic of the individual and not as dependent on peculiarities of the small specimen of choroid plexus that was imaged, we compared morphology data from three randomly sampled specimens of ChP from each of seven cases. We found that samples from the same individual strongly correlated with each other (average r of 0.91) compared to across samples (average r of 0.74) (Fig. 3). When analyzed by multivariate analysis of variance (MANOVA), BB morphologies were found to be statistically different across individuals (p-value=0.005), with univariate statistics showing differences in most of the morphological categories (Table S1). Data were further visualized using principal component analysis, and vectors were superimposed to show the relative influence of each of the included features (Fig. 4; associated scree plot shown in Fig. S4).

**Fig. 4.**
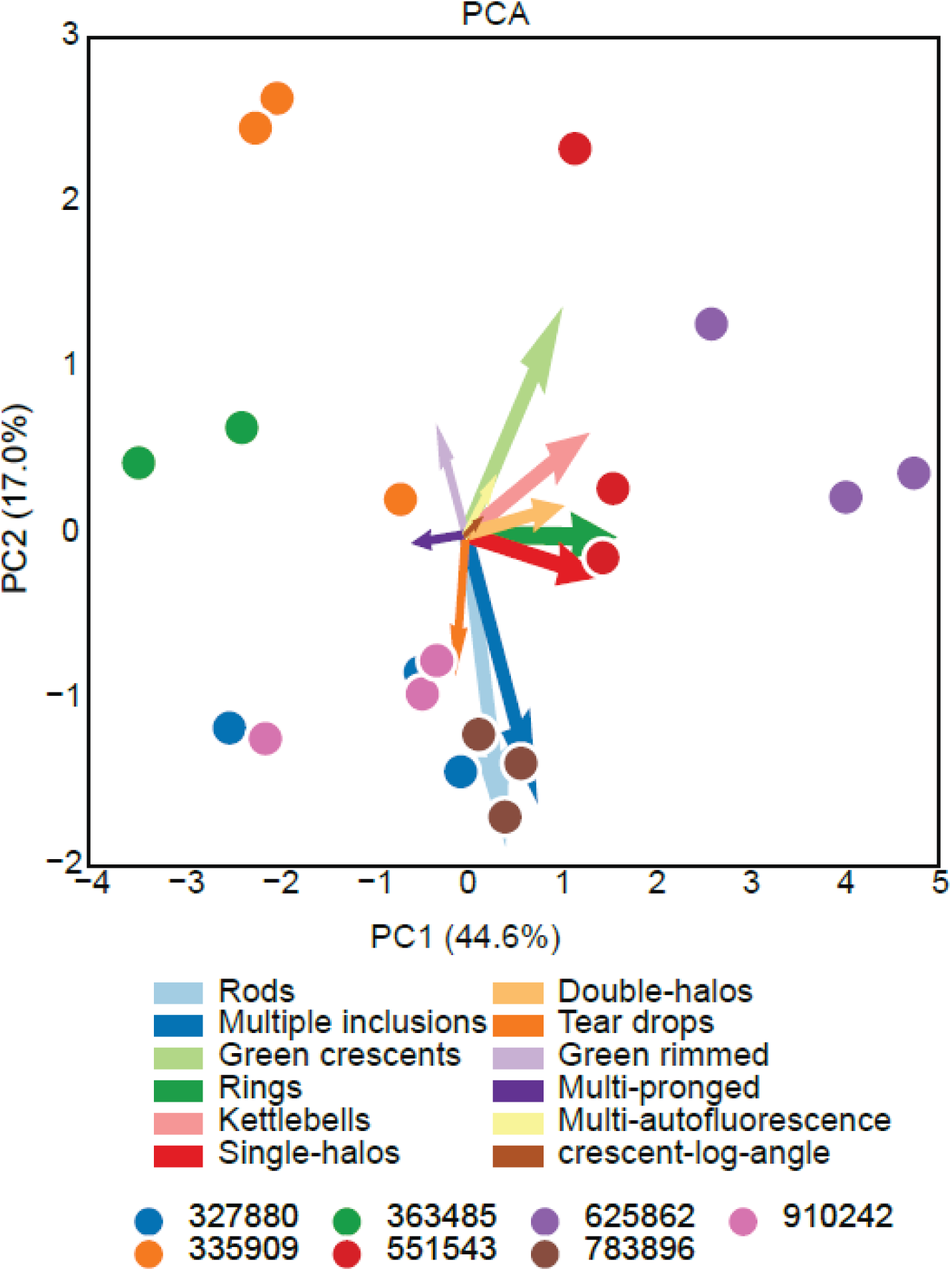
Principal component analysis of BB morphologies across 7 cases. Points of the same color represent different samples from the same case. Arrows represent the contribution of the different morphological categories to the principal components. All cases had three samples analyzed except for 363485, which had two. Samples from the same case tended to cluster. The associated scree plot is shown in Fig. S4.

Next, we expanded our BB morphology analysis to a larger cohort of 37 cases (Fig. 5; associated scree plot shown in Fig. S5). Principal component analysis showed that much of the variation across cases was driven by annular BB morphologies (rings, kettlebells, halos) represented in principal component 1 (PC1) and by MI and rods represented in PC2.

**Fig. 5.**
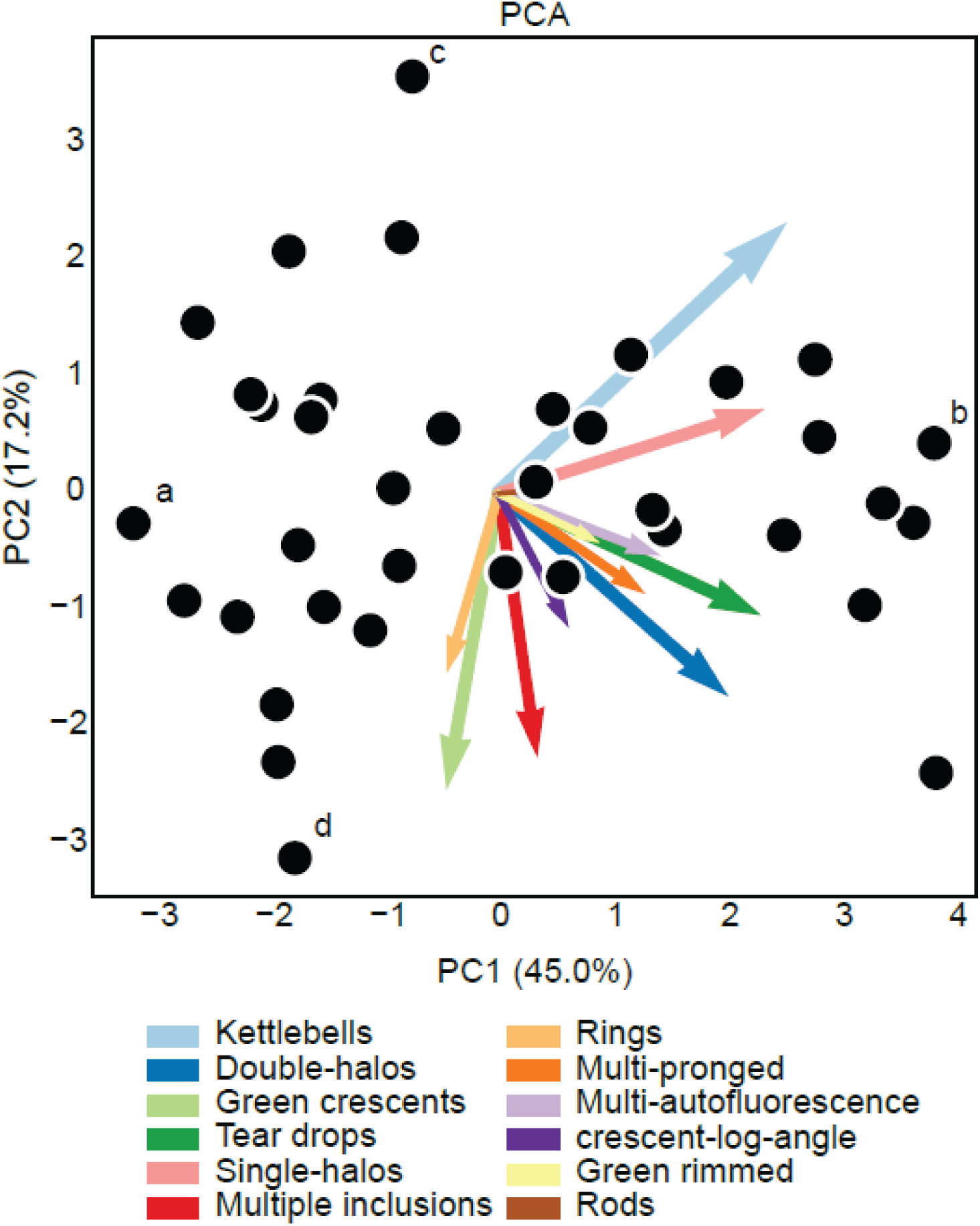
Principal component analysis of BB morphologies across 37 cases. Colored arrows represent the contribution of different morphological categories to the principal components. The spread of points highlights the variability of morphologies across cases and is driven by changes in annular morphologies along PC1 and by changes in rods and multiple inclusions along PC2. Lowercase letters **a-d** refer to individual cases that differed the most along each of the two principal components and that are considered further in Fig. 6. The associated scree plot is shown in Fig. S5.

These variations were confirmed by visual inspection of samples representing the left, right, top and bottom extremes of the principal component analysis (Fig. 6). The ‘right’ sample (positive loading on PC1) had more annular morphologies (rings, kettlebells, single- and double-halos) compared to the ‘left’ sample (negative loading on PC1), which had few to none and instead was mostly composed of crescent-like morphologies (crescents and green-only crescents). Additionally, the ‘bottom’ sample (negative loading on PC2) had more MIs and rods compared to the ‘top’ sample (positive loading on PC2), which had few to none.

**Fig. 6.**
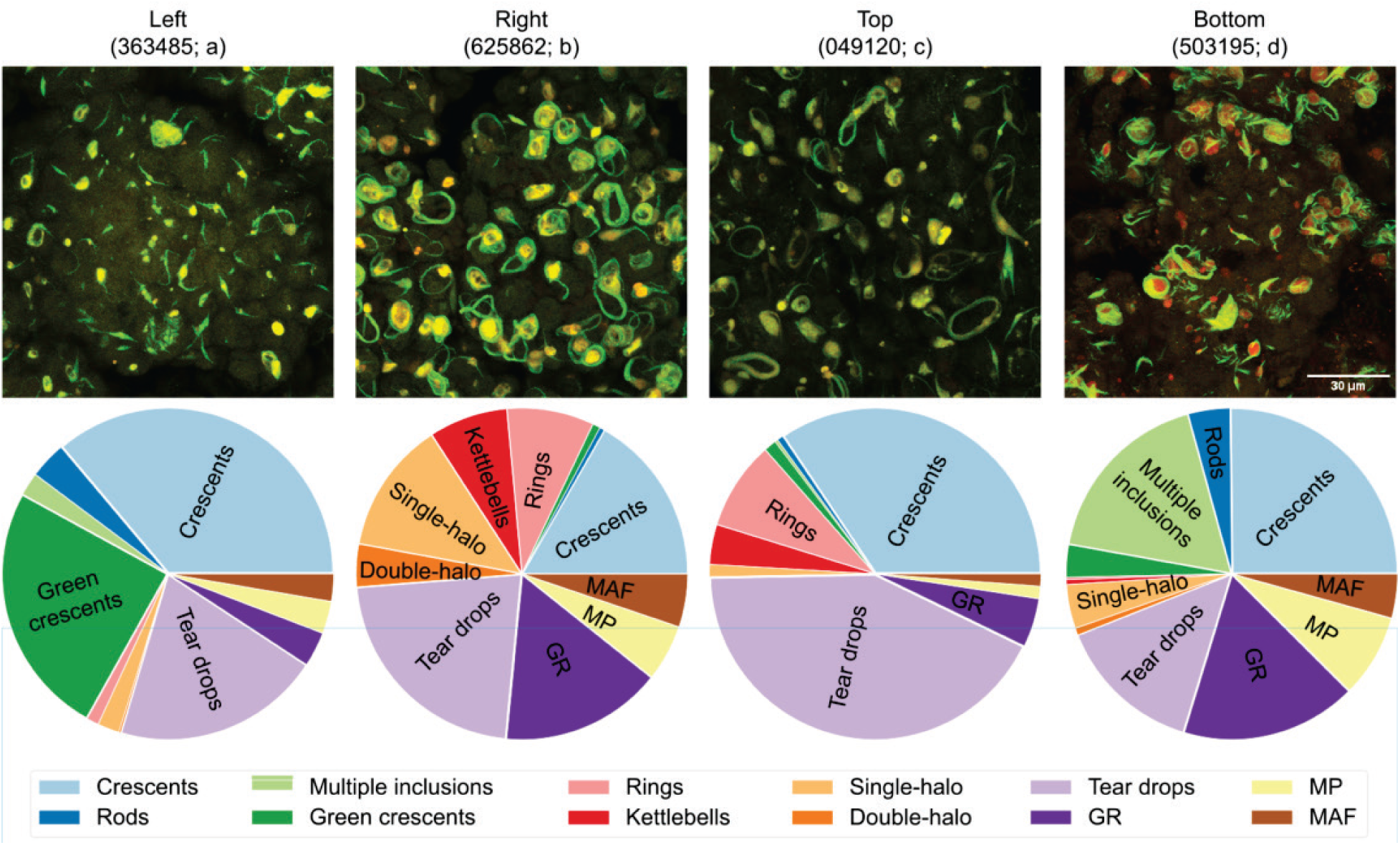
Visual comparison of BB morphology variation. Images and pie charts for cases labeled a-d in Fig. 5. Images are max intensity projections of ThS-stained BBs. Pie charts represent the morphological composition of the selected cases. Case a (363485), which showed negative loading on PC1, had fewer annular morphologies and more crescent morphologies than case b (625862), which showed positive loading on PC1. Case c (049120), which showed positive loading on PC2, had more multiple inclusions and rods compared to case d (503195), which showed negative loadings on PC2.

### Biondi body morphologies trend differently in Alzheimer’s disease

Given the variation of BB morphologies across individuals, we considered factors that may impact BB morphology. Our tissue samples contained a large number of Alzheimer’s disease (AD) cases, motivated by prior reports of an association between AD and BB prevalence [10, 11], although we did not detect any such relationship in our own systematic study of atrium samples from the lateral ventricle [19]. We compared BB morphologies from individuals with and without AD, including age and sex as covariates. MANCOVA analysis showed no difference with respect to age or sex, but a near-significant difference was seen with AD status (p=0.055). Within AD individuals, prominent morphological differences included increases in ring/kettlebell morphologies and a decrease in multiple small inclusions (Fig. 7).

**Fig. 7.**
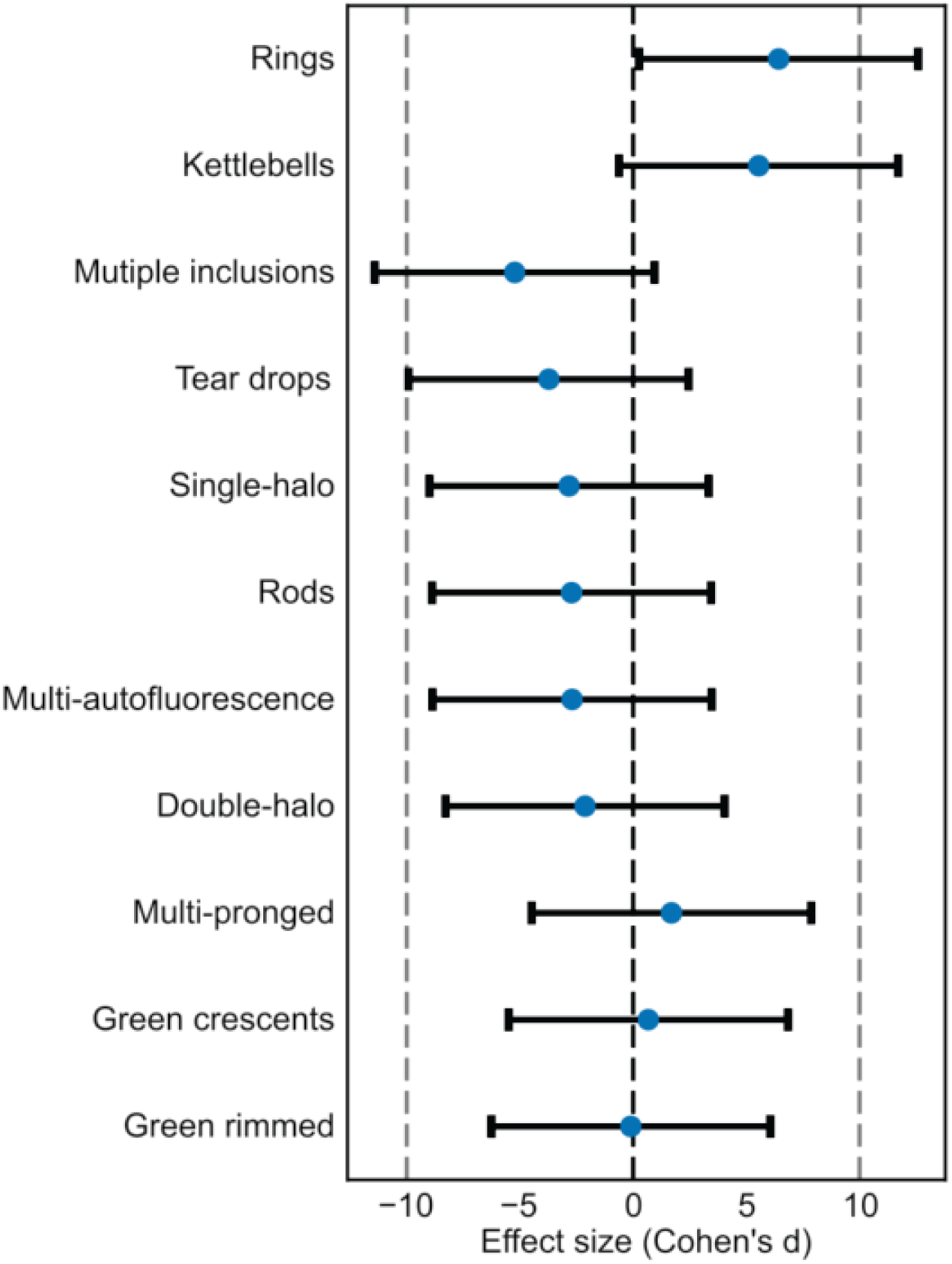
Rings and kettlebell morphologies are higher in AD. Graph showing the standardized AD effect on BB morphologies based on the MANCOVA from Table 2. Estimates are calculated and reported for effect sizes in terms of the AD fold-increase or fold-decrease in relative balance of each morphological type with respect to spear crescents. Effect sizes are then standardized as Cohen’s d on a logarithmic scale, quantifying approximately the difference in balance in standard deviation units. Error bars estimate nominal 80% confidence intervals for the population value.

**Table 2.** MANCOVA analysis.

| Effect | P-value |
|---|---|
| AD status<sup>1</sup> | 0.055 |
| Age | 0.779 |
| Sex<sup>2</sup> | 0.980 |

<sup>1</sup> AD, n = 17; non-AD, n = 20
<sup>2</sup> Males, n = 25; females, n = 12

### Certain BB morphologies may fall along a continuous progression

It seemed possible that certain morphologies such as tear drops and crescents represent early stages of BB development, with other, more complex, morphologies such as rings and kettlebells representing more mature forms. To test this hypothesis, as proxies for BB age/maturity, we correlated BB prevalence and load data from our accompanying study [19] with the relative proportions of each morphological category from the present study (Table 3). Significant positive correlations included BB prevalence with rings, kettlebells, double-halos, and MP, whereas BB prevalence was significantly negatively correlated with tear drops. BB load also showed positive significant correlations with the more complex kettlebell and MP morphologies. The age of the individual donors also was significantly associated with the prevalence of both kettlebells and multi-pronged morphologies (Table 3). In addition, the youngest individual in the study, case #363485, the 16-year old untreated type 1 diabetic who was a clear high outlier in our study of BB prevalence [19], possessed a remarkable abundance of thin BBs and simple teardrop morphologies (Supplemental file 1).

**Table 3.** Correlations of different indicators of time of accumulation with the relative abundance of BB morphologies suggest a morphological progression.

| Morphology | BB prevalence<sup>1</sup> |  | BB load<sup>2</sup> |  | age |  |
|  | r | p | r | p | r | p |
|---|---|---|---|---|---|---|
| Crescents | 0.06 | ns<sup>3</sup> | 0.03 | ns | -0.06 | ns |
| Rods | -0.12 | ns | -0.16 | ns | 0.05 | ns |
| MI | 0.08 | ns | 0.05 | ns | 0.09 | ns |
| Green crescents | -0.35 | ns | -0.37 | ns | -0.17 | ns |
| Rings | **0.43**<sup>4</sup> | **0.028** | 0.31 | ns | 0.20 | ns |
| Kettlebells | **0.60** | **0.001** | **0.60** | **0.001** | **0.36** | **0.028** |
| Single halos | 0.06 | ns | -0.03 | ns | 0.13 | ns |
| Double halos | **0.41** | **0.037** | 0.27 | ns | 0.23 | ns |
| Tear Drops | **-0.54** | **0.005** | -0.28 | ns | -0.30 | ns |
| GR | -0.02 | ns | -0.20 | ns | -0.05 | ns |
| MP | **0.50** | **0.010** | **0.43** | **0.030** | **0.34** | **0.036** |
| MAF | 0.29 | ns | 0.23 | ns | 0.14 | ns |
| Crescent log-angle<sup>5</sup> | 0.24 | ns | 0.24 | ns | 0.02 | ns |

<sup>1</sup> Fraction of CPECs containing any BB as seen in 5-**µ**m sections [19]
<sup>2</sup> Fraction of CPEC area occupied by ThS staining as seen in 5-**µ**m sections [19]
<sup>3</sup> ns, p > 0.05
<sup>4</sup> Significant correlations are displayed in bold
<sup>5</sup> Degree of curvature of crescents (see Fig. S3).

These results are consistent with a progression towards more complex forms such as rings and kettlebells and away from simpler forms such as tear drops, as well as a progression towards double-halos, which would be judged as more complex than single halos. Similarly, the presence of additional ThS-positive prongs is consistent with a more complex BB morphology in the MP category. The band of ThS-stained material in a BB ring often appeared thinnest on the side opposite the AF, which is consistent with a transition from crescents to rings by fusion of the tips of the two prongs, although there were exceptions involving thicker bands that did not vary in thickness along the circumference of the ring or kettlebell. On the other hand, we did not observe any correlation with the degree of curvature within the crescent category (Table 3), which might be unexpected, as greater angles would be associated with an increased length of the prongs, a kind of progression. A possible explanation is the continued addition of new, straighter and shorter crescents along with a disappearance of longer and curved crescents as they merge to form rings.

Why would BBs adopt crescent and ring/kettlebell morphologies? One possibility is that the extension of the amyloid fibers proceeds along a nearly spherical scaffold. As shown in Fig. 8, we have found that many of the ThS-positive rings and kettlebells enclose large lipid droplets that can be stained by using oil red O, suggesting that these lipid droplets, which increase in prevalence with age [35], may comprise that scaffold.

**Fig. 8.**
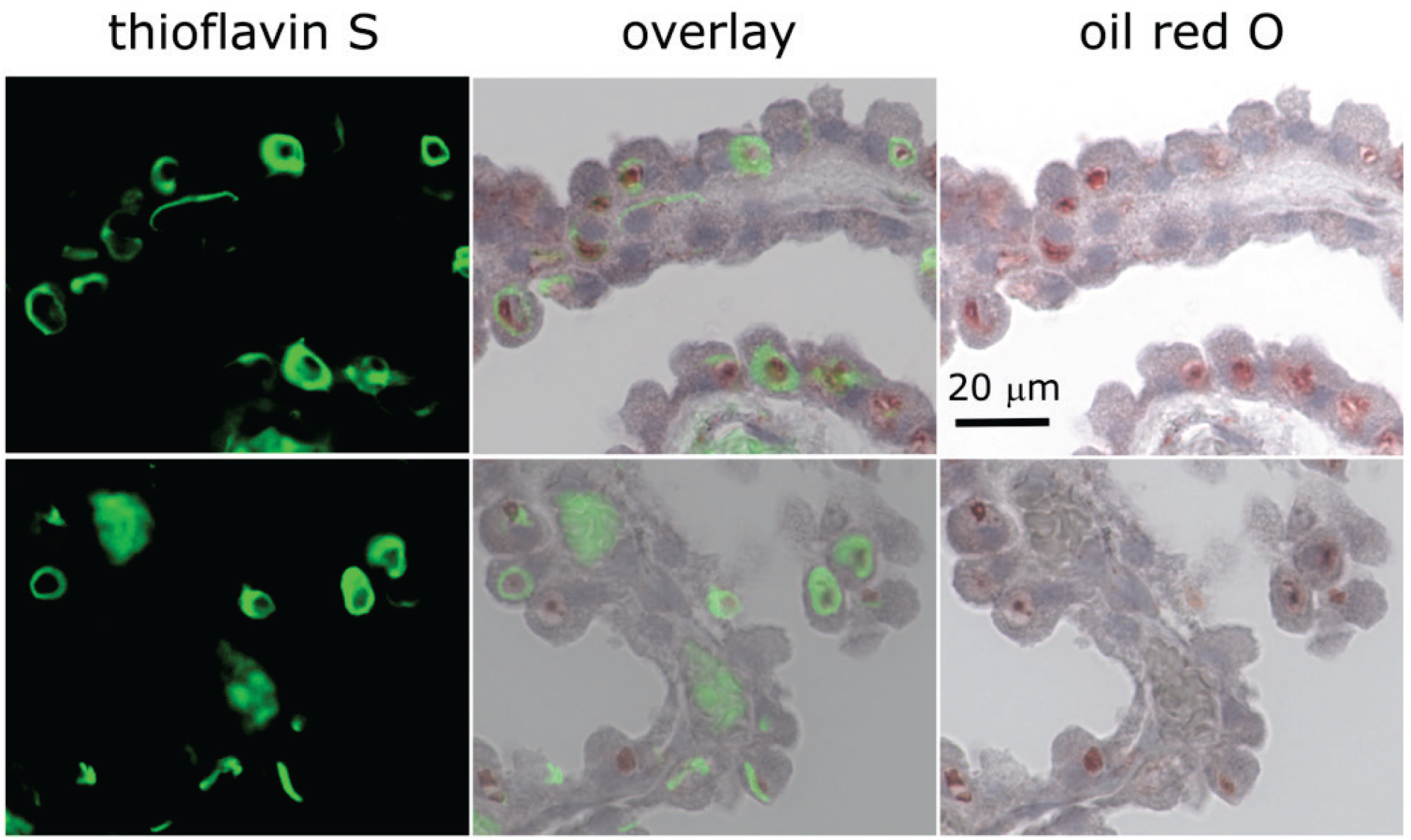
Rings and kettlebell morphologies often embrace large lipid droplets. A 12-μm cryosection was stained simultaneously with ThS and Oil red O to label lipid droplets, followed by a light hematoxylin counterstain, and the resulting fluorescent and brightfield images were overlaid.

## DISCUSSION

A striking difference between BBs and other known amyloids is their morphologies. Most known amyloids have amorphous plaque or tangle-like appearances [24, 25], while we have found that BBs, which are intracellular, have very ordered, often complex 3D morphologies, many of which have been unappreciated in prior studies of their 2D appearance in thin sections. We further found that these morphologies, when annotated into reliably defined categories, lended themselves to a quantitative analysis that revealed that individual people differed significantly in their relative proportions, given that different specimens of choroid plexus from the same individual showed similar distributions. Combined with our prior finding of differences between individuals in BB prevalence and load [19], as well as incorporating additional features such as the size and number of BBs in CPECs, BB morphologies may yield a meaningful “fingerprint” reflecting historical or intrinsic differences between people that might further be related to their brain health, especially given that they precede most forms of neurodegeneration [19].

Analysis of multiple samples from choroid plexuses taken from different individuals established the statistical uniqueness of these individuals (Fig. 4), and yet a survey of samples from a larger group of people did not show obvious clustering into different subgroups (Fig. 5). Because our analysis of correlations with BB prevalence and load [19] suggested that some of the distinct categories that we defined may actually lie along continuous progressions of maturation, the absence of distinct clusters may not be entirely surprising, although it is also possible that analysis of additional cases will identify meaningful statistical clusters.

Continuums of maturation may include crescents -> rings or kettlebells, fewer prongs -> more prongs, and single halos -> double halos. It seems likely that the continued elongation of prongs in the crescent group ultimately can cause them to fuse and become rings or kettlebells, as most of the crescents are remarkably symmetrical, and many of the rings are thinnest on the side opposite the AF core. The symmetry and possible fusion of prong tips also suggests the existence of a scaffold along which the crescent grows.

One possible explanation for different morphologies that are not along the same maturation pathway is that they represent aggregates of different amyloidogenic peptides or proteins. Recent studies have identified the amyloidogenic transmembrane protein TMEM106B as a likely component of most BBs, although select images suggest that some amyloid dye-labeled Biondi bodies may not stain with antibodies to this protein [20], and therefore a more thorough assessment of additional cases may be needed to determine whether all of the BBs we have categorized here contain TMEM106B. Additionally, a single amyloid protein such as tau, which can adopt different fibril structures that vary across different tauopathies [26], also exhibits a variety of morphologies [24]. Studies on other common types of amyloids have shown that aggregates often include many associated proteins [27–29] and can contain a variety of post-translational modifications [30], any of which might contribute to the formation of distinct morphologies. Another possible explanation is that cross-seeding by different amyloids could contribute to these different morphologies.

Although just missing the commonly used p < 0.05 threshold (p = 0.055), we found that AD status was associated with a distinct distribution of morphological categories, including a higher proportion of rings and kettlebells and a lower proportion of clustered multiple, small inclusions. This finding suggests the possibility either that the formation and/or maturation of rings and kettlebells within their continuum is enhanced in AD or that the removal of these complex BBs is impaired.

The distinct protein/amyloid and lipid/lipofuscin core components present in most BBs are not seen in other amyloids. Electron microscopy studies have shown association of BBs with lipid droplets and lysosomal-like structures [13, 14], and a recent study has shown that BBs colocalize with the lysosomal markers hexosaminidase A and cathepsin D [20]. Lastly, studies have found that interaction of specific protein residues with cell membranes can result in protein unfolding and promote amyloid aggregation (31-34).

The involvement of TMEM106B [20,21], a lysosomal membrane protein, in seeding and comprising BBs is particularly interesting in this context. In summary, we found that BBs can take on a large variety of striking 3D morphologies, the majority of which can be classified into distinct categories. These morphologies differ across individuals, may differ with respect to AD status, and may include morphological progressions. It is possible that the different categories and levels of maturation have different effects on CPEC function, as well as specific relationships with brain health, highlighting the need for further study.

## ACKNOWLEDGEMENTS

We thank the brain donors and their families for making our research possible, as well as the neuropathology and other technical staff at UCI who were responsible for choroid plexus dissection and maintenance of tissue repositories and donor metadata. We also thank Karan Bhatt, Nolin Togashi, Andy Lin, Binh Nguyen, and Albert Li, who made contributions to the morphology annotations reported here, as well as Alexander Hao, Olivia Danhu, Chenyu Zhao, Jacob Ghahremani, Juslyn Chan, and Ashley Nguyen, who conducted preliminary studies and/or helped assess crescent morphological parameters.

---

**Table S1.**
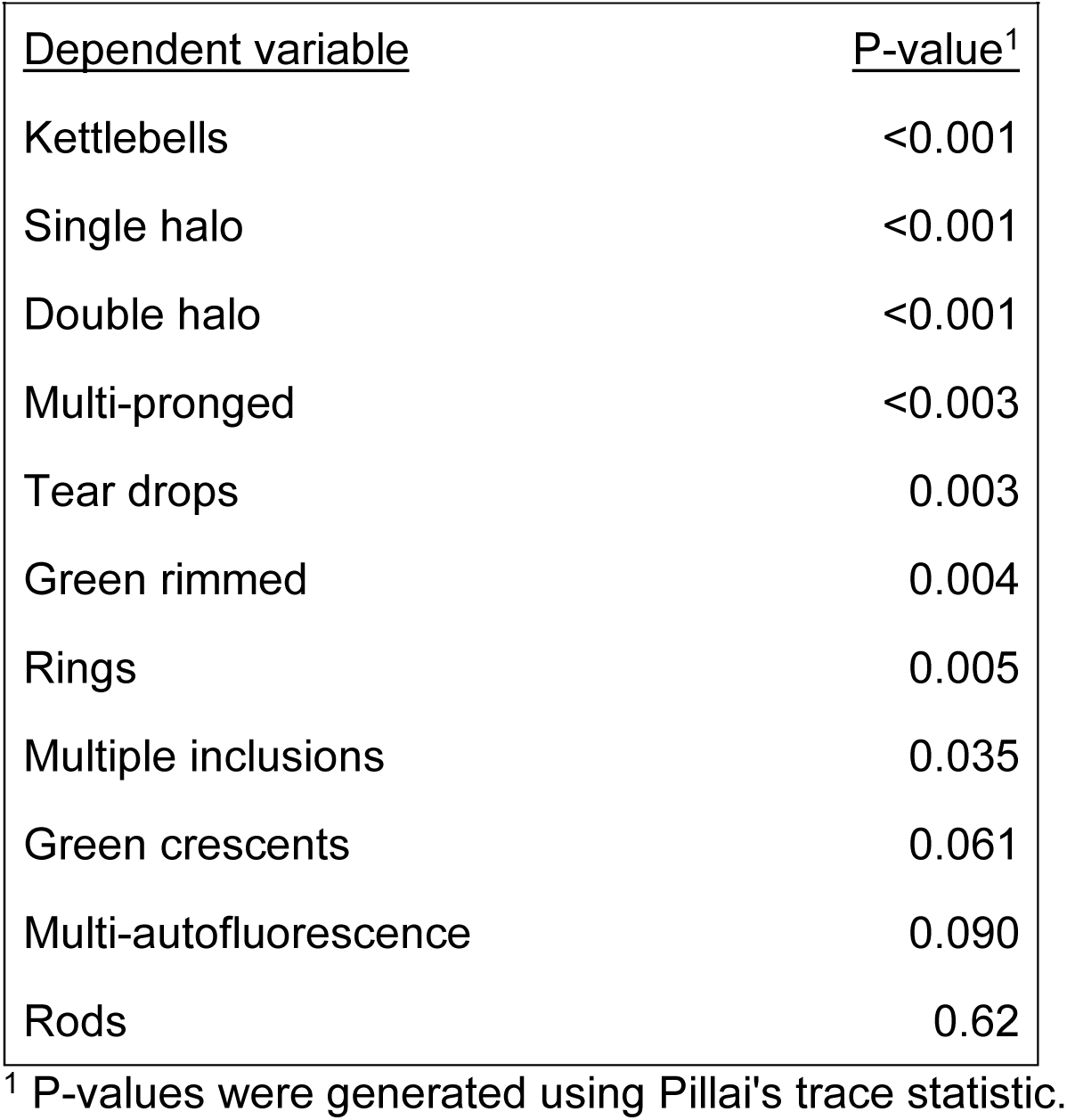
Univariate statistics following MANCOVA show that many BB morphologies differ across seven individuals

**Fig. S1.**
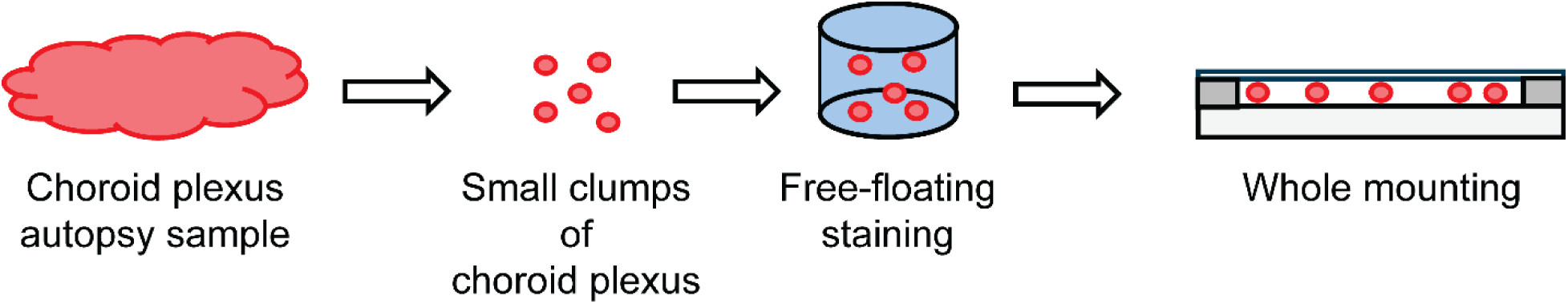
Schematic of the ChP whole-mount workflow. Small clumps of ChP tissue are micro-dissected from ChP autopsy samples and stained using a free-floating ThS and Hoechst staining protocol. The stained clumps of tissue then are mounted and cover-slipped on slides with spacers to reduce tissue and BB distortion. Fields are then imaged using confocal microscopy to generate 3-D reconstructions in Imaris software.

**Fig. S2.**
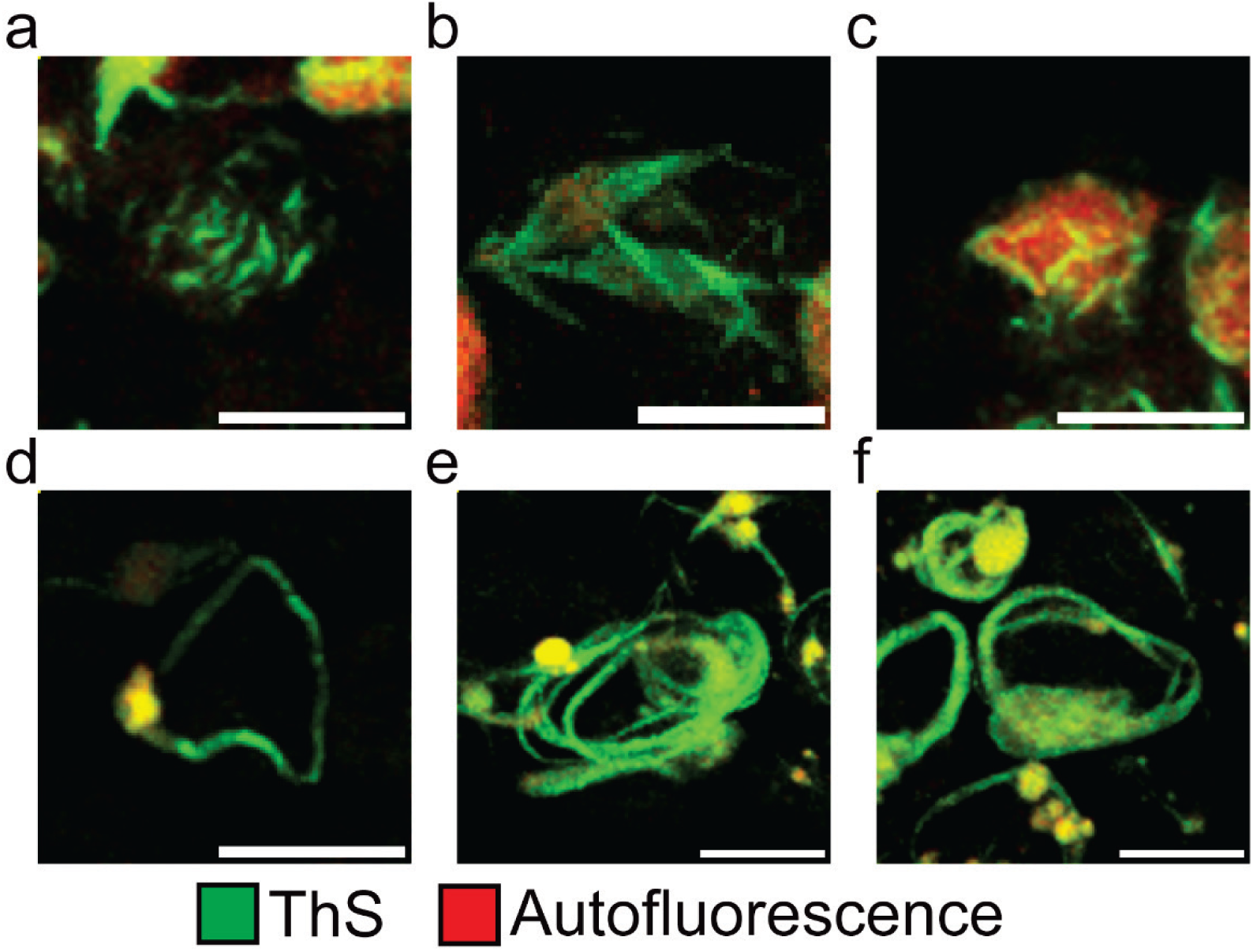
Examples of the range of morphologies not entirely captured by our chosen categories. The multiple inclusion category involved cases with multiple, poorly formed, small ThS-positive entities (**A**) as well as more well-formed, slightly larger inclusions (**B**), with intermediate types resisting binary classification. In one case (#503195), multiple small inclusions were seen to decorate brightly autofluorescent spheroids (**C**). Rings, while typically occupying one plane, occasionally curved abruptly (**D**). Some ring-like inclusions were difficult to categorize, being packed tightly together or involving multiple loops and multiple patches of autofluorescence (**E**). Occasionally the two prongs of a crescent bypassed each other, curving back towards the autofluorescent core (**F**).

**Fig. S3.**
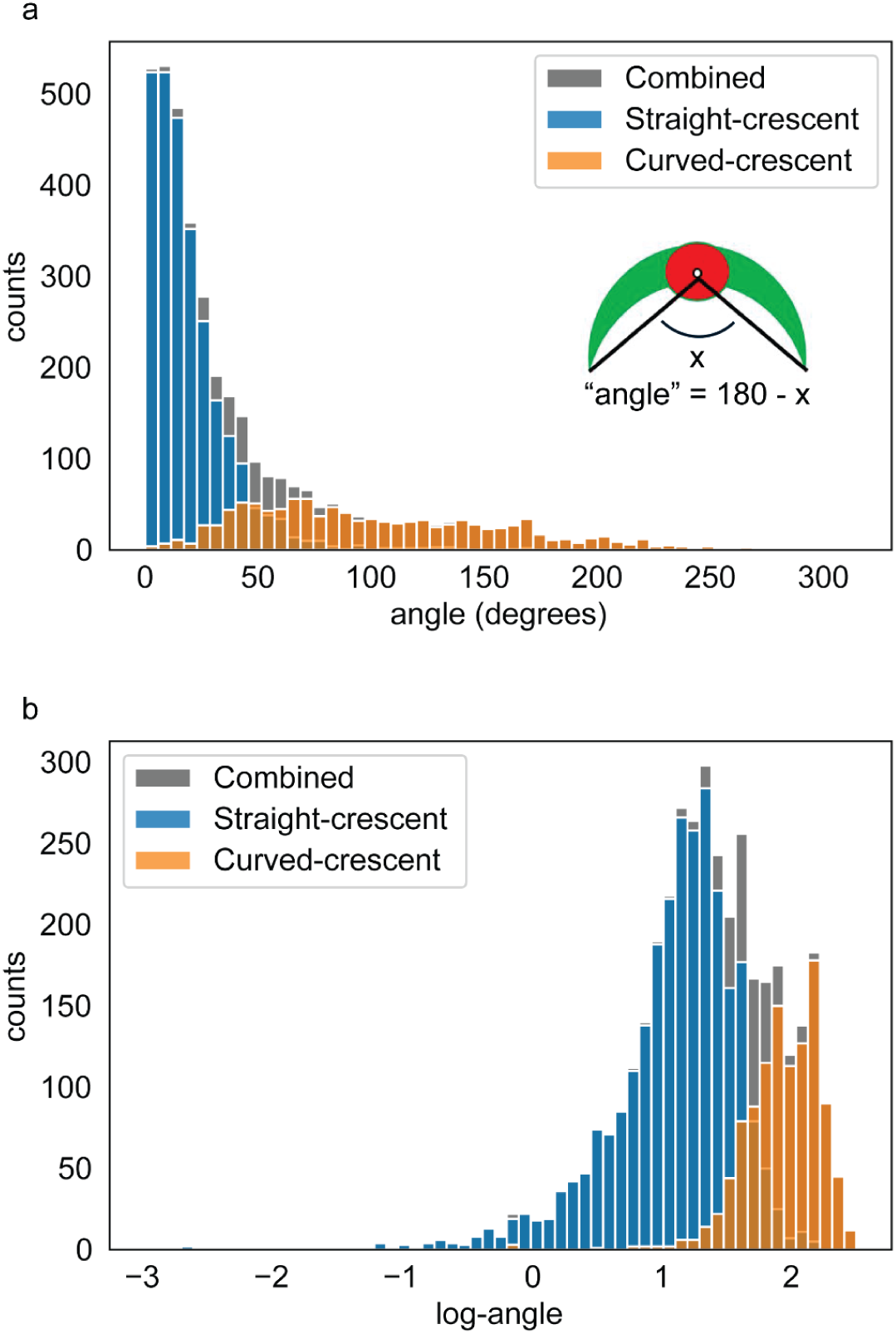
Straight and curved crescents lack a clear distinction in curvature. (**A**) Crescents were rotated in Imaris software to maximize the angle formed by the two prongs, and a screenshot was then taken and opened in ImageJ or custom software. Angles “X” were measured and subtracted from 180 degrees to obtain a value that increased with increasing curvature of the crescent. The histogram shows the values for all crescents obtained in the study, bins shaded blue for those originally classified as straight and orange for those originally classified as curved. (**B**) The values in **A** were then logarithmically transformed for better assessment of possible modes and for subsequent statistical analyses.

**Fig. S4.**
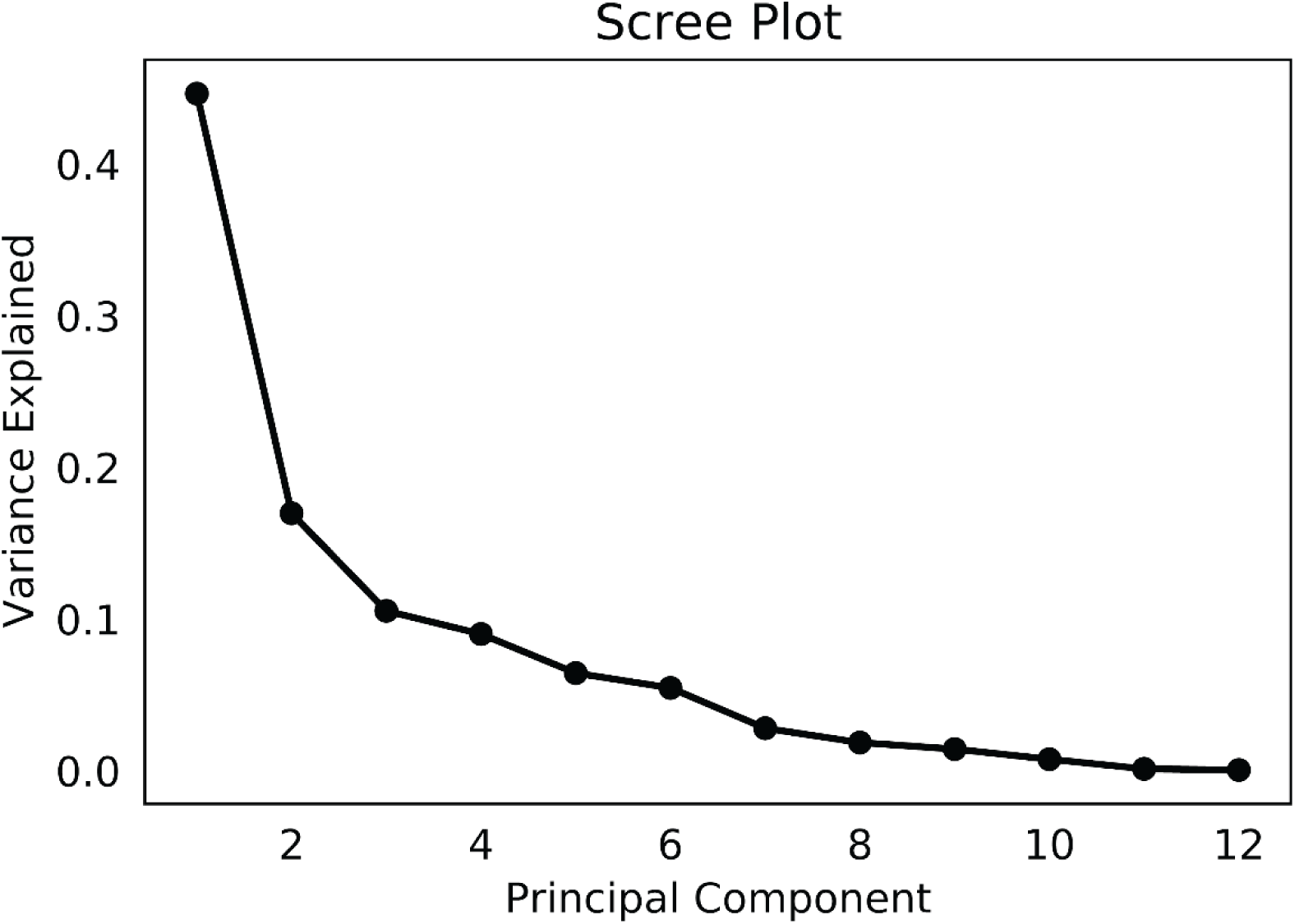
Scree plot for repeated samples PCA shown in Fig. 4. The first two principal components account for 61.6% of the data variance.

**Fig. S5.**
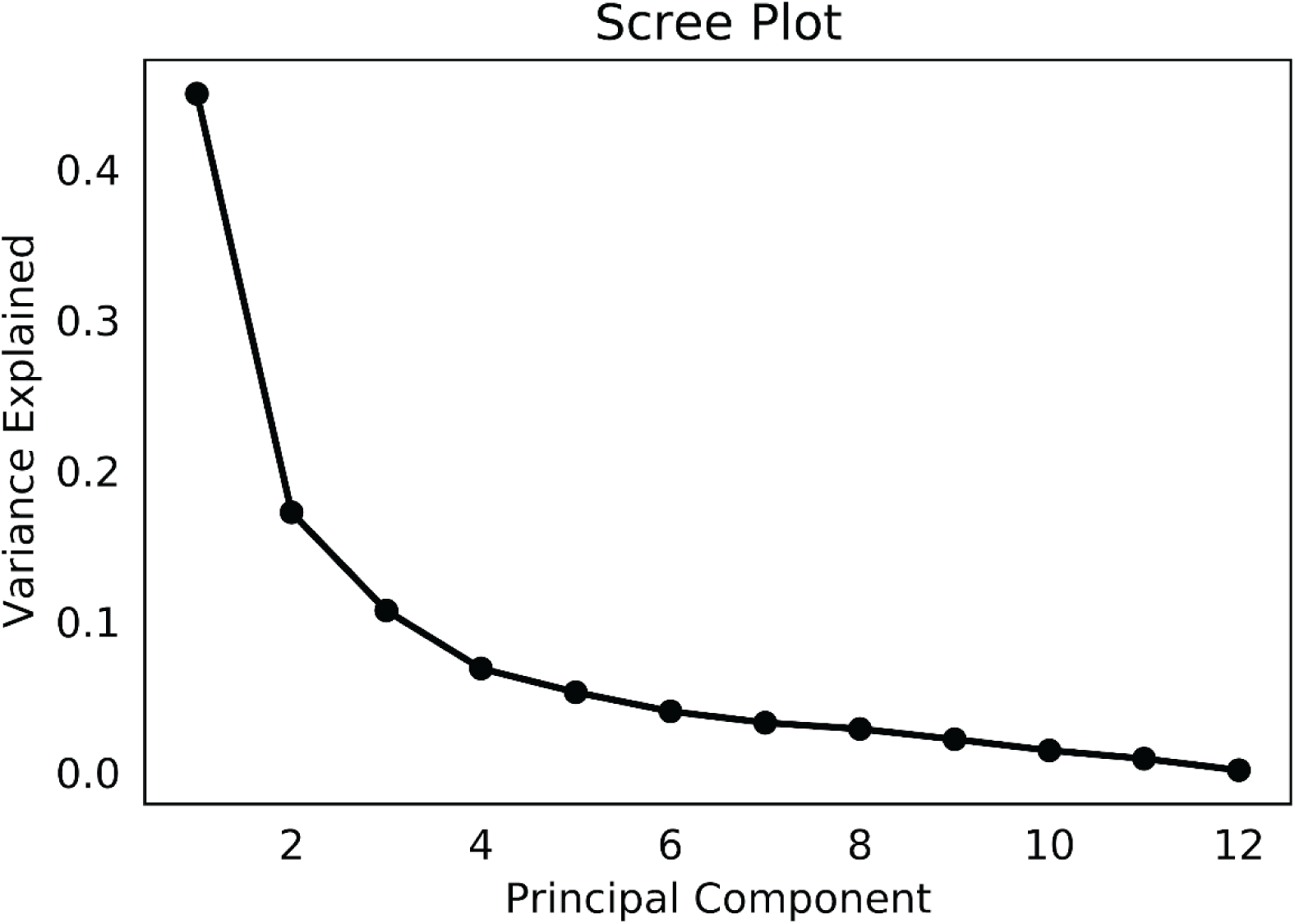
Scree plot for the 37-sample PCA shown in Fig. 5. The first two principal components account for 62.2% of the data variance.

